# Analgesia-induced Conditioned Place Preference Distinguishes Weight-Bearing Pain and Persistent Osteoarthritis Pain

**DOI:** 10.64898/2026.11.29.770029

**Authors:** Natalie S. Adamczyk, Anne-Marie Malfait, Victoria Eaton, Shingo Ishihara, RE-JOIN consortium investigators, Tamara King, Rachel E. Miller

## Abstract

**Background:** Osteoarthritis (OA) pain is described by patients as including both intermittent pain associated with joint use and persistent pain that continues at rest. In experimental models of OA, analgesia-induced conditioned place preference (CPP) has been used to assess persistent pain in inflammatory and monosodium iodoacetate arthritis (MIA) models, but a validated protocol for surgical mouse models is lacking. We aimed to develop and validate a CPP paradigm for detecting persistent joint pain in mouse models of inflammatory and OA knee pain.

**Methods:** C57BL/6 mice underwent either intra-articular complete Freund’s adjuvant (CFA) injection to induce inflammatory joint pain (male) or partial medial meniscectomy (PMX) to induce OA (male and female). CPP was assessed using three-day or four-day protocols in two independent laboratories. Conditioning was induced with intra-articular lidocaine or intraperitoneal gabapentin (30 mg/kg). Weight-bearing asymmetry was also measured.

**Results:** In both laboratories, mice with CFA-induced inflammatory knee pain developed significant preference for the lidocaine-paired chamber at the time of peak weight-bearing asymmetry, whereas saline-treated controls did not. This preference resolved when inflammation and weight-bearing deficits subsided. In contrast, PMX mice exhibited persistent weight-bearing asymmetry but failed to develop lidocaine-induced CPP using either three-day or four-day protocols, despite lidocaine improving weight-bearing asymmetry. Systemic gabapentin induced CPP in male and female mice in PMX but not sham-operated controls and improved weight-bearing asymmetry. Findings were reproduced across two institutions.

**Conclusions:** Analgesia-induced CPP provides a reproducible measure of persistent joint pain in inflammatory and surgically-induced osteoarthritis models. Lidocaine-induced CPP reliably detected inflammatory joint pain but not OA-associated persistent pain in the PMX model, despite reducing weight-bearing pain. In contrast, gabapentin elicited robust CPP and improved weight-bearing asymmetry after PMX. Combining CPP with evoked pain measures may improve preclinical evaluation of analgesic therapies targeting distinct components of OA pain.

## Introduction

Osteoarthritis (OA) is the most common form of arthritis and a leading cause of pain and disability worldwide (1,2). Pain is the primary symptom driving patients to seek treatment and is the main determinant of quality of life and functional impairment in OA (3). OA pain is heterogeneous, often differentiated by intermittent pain during joint use in the presence or absence of persistent joint pain that does not abate with joint rest (4–7). Current pharmacological management is largely limited to non-steroidal anti-inflammatory drugs (NSAIDs), which must be used with caution in patients with cardiac disease, renal impairment, or who are at risk of gastrointestinal bleeding (8). The failure of anti-nerve growth factor antibodies to be FDA-approved due to unexplained adverse effects on joint structure highlights the need to use animal models that can capture both structural changes and translationally relevant aspects of the OA pain phenotype (9).

Preclinical animal models have been instrumental in understanding OA progression and pain pathology. Prior research using the monosodium iodoacetate (MIA) model demonstrated that rodent models of arthritis knee joint pain can be used to capture both intermittent joint use pain such as shift in weight away from the OA knee joint and persistent knee joint pain using analgesia-induced conditioned place preference (10–12). However, such models have been criticized for failing to recapitulate OA joint pathology and structural progression (13). Therefore, many labs have switched to using OA mouse models that induce joint destabilization such as the destabilization of the medial meniscus (DMM), anterior cruciate ligament rupture (ACLR), and partial medial meniscectomy (PMX) (14–19). Pain-related behavioral assessments in preclinical OA animal models can be divided into two main classes, measures of mechanical sensitization and measures of spontaneous behavior. Measures of mechanical sensitization can include von Frey fiber or pressure algometer testing to determine a withdrawal threshold (20). On the other hand, measurements of spontaneous behavior can include weight-bearing analysis, gait analysis, voluntary wheel running, or overall activity monitoring (20). Notably, many of these measures can reflect a combination of joint use pain and persistent pain. Conditioned place preference (CPP) to analgesia was developed to assess persistent pain that is not in direct response to joint challenge, such as forced positioning in commonly used weight-bearing measures or joint use during wheel running. Other measures such as gait analysis and overall activity monitoring have yielded mixed results, with some seeing robust changes in behaviors whereas others report minor to non-significant changes (21). The clinical correlates of these types of tests also have shown changes correlated with pain in OA patients (22,23). However, which assay best translates to the patient description of persistent joint pain is still up for debate.

The conditioned place preference (CPP) paradigm has been widely used in preclinical models to study the rewarding and aversive nature of drugs (21,24,25). Unlike tasks that assess overall activity, the CPP paradigm tests whether administration of a drug elicits a preference or aversion for an associated environment. For example, the CPP paradigm can demonstrate that an analgesic drug provides pain relief by eliciting CPP (the animal returns more to the compartment where it was given the analgesic drug compared to the compartment where it was given vehicle). However, to interpret whether the CPP outcome is linked to pain, the same analgesic should not produce CPP in healthy mice (26). Therefore, use of opioids in this test is not recommended since the addictive quality of opioids will induce CPP in both healthy animals and in animals that are in pain. While the analgesia-induced CPP paradigm has been utilized in models of inflammatory joint pain, such as the MIA and collagen antibody-induced arthritis models, a protocol for surgical OA models in mice is absent (10,12,27,28). The goal of this study was to develop a CPP protocol in a surgical mouse model of OA (PMX) and in a model of acute inflammation of the knee joint using complete Freund’s adjuvant (CFA). We used peripheral nerve block by intra-articular injection of lidocaine, as this treatment does not directly induce CPP in healthy non-pain conditions (*i.e.,* the drug is not producing place preference due to addictive qualities) (10–12). We also used systemic administration of gabapentin based on its utility in producing CPP in other models of chronic pain (28–31). Finally, to demonstrate reproducibility of the protocol, the paradigm was validated in more than one laboratory.

## Methods & Materials

### Animals

Male or female wild type (WT) C57BL/6 mice were ordered from Jackson Laboratories at the age of 10-11-weeks and were acclimated in housing in Rush University’s and the University of New England’s (UNE) vivariums with access to food (Teklad Global 18% Protein Rodent Diet, Inotiv #2018, Rush University; Envigo Global 2018 diet, University of New England) and water ad libitum. Mice were kept on a 12-hour light/dark cycle (7am-7pm) in both vivariums. Experiments were performed when the animals reached 12 weeks of age at both institutions. All procedures were approved by the institutional animal care and use committee (IACUC) at each institution.

### Complete Freund’s Adjuvant (CFA) model of acute inflammatory pain

CFA injections were performed as previously described (32,33) in male mice. Briefly, under isoflurane anesthesia (1-1.5% in O_2_), one knee was shaved and the patellar tendon was identified (Rush = right knee; UNE = left knee). With a 30G needle a subpatellar, intra-articular (i.a.) injection of CFA (Millipore, 344289) (5 µL stock) or saline (5 µL) was performed. The day of injection is considered Day 0 (D0).

### Weight-bearing Asymmetry

#### Lab 1, Rush

Weight-bearing at Rush University was conducted as previously described (32–34). Briefly, mice were habituated to the task using a cage void of stimulus other than 20 strings half baited with a honey nut cheerio. Mice were given one hour to pull all 20 strings. For testing, mice were fasted overnight, and the following morning mice were required to pull a cheerio baited string three times and the weight-bearing was recorded during each of the pulls. An asymmetry score was calculated by subtracting the weight placed on the right from the left then averaged over the three trials.

#### Lab 2, UNE

Weight-bearing at the University of New England was conducted using commercially available incapacitance meters (Bioseb) that force a posture that ensures weight-bearing on the hindlimbs placed on two separated sensory plates as previously described (11). Briefly, mice were habituated to chambers for 3-10 minutes, 1-3 times (over multiple days) before testing days/sessions. At baseline and on testing days, mice were allowed to acclimate in the chamber for 2-5 min or until settled, prior to recording. Mice underwent one testing session/day where 3 consecutive readings were taken (7–10 min duration). The three consecutive readings did not require a shift in rodent position or any other manipulation and readings were accomplished by pushing a button.

### CFA conditioned place preference

#### CFA three-day protocol with Lidocaine

##### Rush

To assess a three-day CPP protocol we utilized a custom built unbiased three chamber design. The apparatus was 8 inches W x 27.5 inches L x 8 inches H. Chambers had door inserts that divided the apparatus into 3 chambers, 2 outer chambers that were 8 inches W x 10.75 inches L x 8 inches H, and an inner chamber that was 4 inches W x 4.75 inches L x 8 inches H. The two outside chambers had distinct visual, tactile and odor cues, stripe vs solid walls, textured vs smooth floors, and watermelon vs vanilla odor. Male mice (n= 16 CFA, n= 12 saline) were assessed for place preference on day 2 and again at day 30 after CFA was injected; weight-bearing was assessed following CPP test on days three and 31 post injection. At Rush University two mice were excluded at the 30-day timepoint during reassessment.

##### UNE

A custom built unbiased three chamber design. The apparatus was 15 inches W x 36 inches L x 15 inches H. Chambers had door inserts that divided the apparatus into 3 chambers, 2 outer chambers that were 15 x 15 x 15 inches, and an inner chamber that was 15 x 6 x 16 inches. The two outside chambers had distinct visual, tactile and odor cues, stripe *vs.* solid gray walls, textured *vs*. smooth floors, and lemon *vs*. vanilla odor. Lighting was calibrated so that mice spent an average of 300 sec per chamber during the 15 min (900 sec) observation periods. Male mice (n=9 CFA, n=7 saline) were assessed for CPP D2 and again after resolution of weight-bearing asymmetry (D28); weight-bearing was assessed after conditioned place preference at each time-point, on day two and day 28 post injection. At UNE 3 saline and 3 CFA mice were excluded for the early time-point and 4 saline and 1 CFA excluded at the late time-point.

For both labs, male, 12-week-old mice underwent a baseline assessment for time spent in each chamber the morning of day 0 (prior to CFA injection), or for the second time point on day 28 or day 26 for labs 1 (Rush) and 2 (UNE), respectively. The early timepoint (day 0 - day 2), was chosen based on prior research demonstrating that injection of CFA into the hindpaw induced spontaneous pain within 24 h that resolved by 4 days after injection (35). During the morning, prior to intra-articular injection of CFA, mice were placed in the center chamber of the CPP apparatus and allowed to free roam across both chambers for 15 min, while being recorded (Pretesting). Recordings were analyzed using automated software (ANYmaze, Stoelting), mice spending greater than 720 s or less than 180 s in either main chamber were dropped from the study, excluding mice that had an intrinsic environmental preference prior to therapeutic pairing. The CFA model was induced following pre-injection baselines for the early time-point, the afternoon of day 0. Mice included in the study were assigned a chamber to receive either lidocaine or saline intraarticularly (i.a.) the following day (Habituation) ensuring that chamber assignments were counterbalanced, half received lidocaine in the striped chamber, and the other half in the solid gray chamber. In the morning all mice were injected under isoflurane anesthesia with saline (5 µL) i.a. in the CFA treated knee then enclosed into either the striped or gray chamber for 30 minutes. In the afternoon animals were injected with 4% lidocaine (5 µL in saline; Sigma L5647-15G) i.a. under isoflurane anesthesia and enclosed in the opposite chamber from the morning. On day 2 (Post-test) (or on day 30 (Rush) or day 28 (UNE)), mice again were placed in the center and allowed to explore both chambers for 15 minutes, and activity was recorded using ANYmaze software. Time spent in the lidocaine paired chamber post training was compared with the time spent in the same chamber pre-training.

### CFA four-day CPP protocol with Lidocaine

#### Rush

A second cohort of male 20-week old CFA mice (n= 15 CFA) was used to determine whether a two-day habituation aided the association of a chamber with lidocaine (10 µL in saline; Sigma L5647-15G). Mice followed the same procedure as the three-day protocol but with a second day of habituation prior to post-testing. Day 0 = pre-test and model induction; Days 1-2 = pairing; Day 3 = post-test.

### Partial Medial Meniscectomy (PMX)

To determine whether CPP was effective in detecting persistent OA knee joint pain we utilized the PMX model due to observations of joint damage and pain-like behaviors such as weight-bearing asymmetry in mice of both sexes (17,33,36–38). PMX surgery was conducted as previously described (33,37,38). Briefly, under isoflurane anesthesia the right knees of the mice were shaved and sanitized. With a scalpel the joint capsule was opened and the medial meniscotibial ligament was severed; approximately 1/3 of the medial meniscus was removed to induce joint destabilization. Sham surgery consisted of the joint capsule being opened then closed. In both cases, the joint capsule was closed via suture followed by closure of the skin incision with suturing. Analgesics were not provided postoperatively at either institution. Day of surgery is considered D0.

### PMX conditioned place preference

#### PMX three-day CPP with Lidocaine

##### Rush

At Rush University, male mice were assessed for weight-bearing asymmetry at baseline and every two weeks postoperatively (n= 15 PMX, n= 15 Sham). CPP was initiated at the earliest onset of weight-bearing asymmetry, which occurred at 10 weeks after PMX surgery. CPP was conducted as a three-day protocol as described above (n= 13 PMX, n= 14 Sham following exclusion) with the exception that lidocaine (i.a. 10 µL 4% lidocaine in saline; Sigma L5647-15G) was injected at a higher volume to ensure that lidocaine saturated the joint space. Mice in this cohort were assessed for CPP again at 14 weeks (n= 9 PMX, n= 12 Sham following exclusion).

#### PMX four-day CPP with Lidocaine

##### Rush

A second cohort of male mice were utilized to assess our four-day CPP protocol; these mice had weight-bearing assessed every 4 weeks (n= 9 PMX, n= 10 Sham). PMX mice from this cohort were assessed for CPP at 20 weeks (n= 10 PMX, n=10 Sham) with 4% lidocaine (i.a. 10 µL in saline; Sigma L5647-15G). At 24 weeks mice (n= 10 PMX) were assessed with CPP once more with added 5% liposomal lidocaine topical cream (Ebanel Laboratories, Inc., Numb520) applied to the skin of the knee joint in addition to the i.a. injection.

#### PMX four-day CPP with Gabapentin

To assess place preference in response to a centrally acting agent, gabapentin was utilized at both institutions. At Rush University a male cohort of mice (n= 14 PMX, n= 15 Sham) underwent four-day CPP at 14 weeks postoperatively. Mice were administered gabapentin intraperitoneally (i.p) (30mg/kg; Spectrum Chemical G1092, dissolved in saline) one hour before placement into the CPP apparatus on habituation days. At the University of New England, female mice (n= 7 PMX; n=10 Sham) at 12 weeks postoperatively underwent the same CPP conditions as the males at Rush University.

## Statistics

All analyses were performed in GraphPad Prism Version 9 or 10.

For weight-bearing or knee width data measured over time, a repeated measures two-way ANOVA Sidak’s post hoc analysis was used to assess differences between sham and PMX mice. For weight-bearing studies comparing pre-analgesic to post-analgesic in one group, paired two-tailed t-tests were used to assess a single group’s response pre- and post-analgesic. Each point represents an individual mouse, and group mean and standard error of the mean (SEM) are presented.

For the CPP analysis, to assess whether the drug exposure increased the time spent in the chamber to which it was paired, the post and pre times spent in the chamber were compared. Because the variance of the change scores could not be assumed equal across groups, within-group effects were tested with separate paired tests. Based on previous reports that lidocaine and gabapentin produce conditioned place preference in other models of rodent pain (10–12,28–31), we hypothesized before data collection that exposure to either drug would increase the time spent in the drug-paired chamber. Accordingly, within-group pre- vs. post-conditioning differences were tested using a paired one-tailed test. The hypothesis tested in each group was H₁: post > pre, such that a decrease in time spent in the drug-paired chamber would not support the hypothesis and would be interpreted as no preference; such results are reported descriptively. The Shapiro-Wilk test was used to determine normality. All of the UNE CPP data passed the test for normality and therefore a one-tailed paired t-test was used. For the Rush CPP data, since all datasets did not pass the test for normality, the non-parametric one-tailed Wilcoxon matched pairs signed rank test was used. A p-value < 0.05 with an increase in the time spent in the drug-paired chamber was considered significant. Each point represents an individual mouse, and in the text, group median and 25-75% interquartile range (IQR) are presented to describe the post-pre time spent in the drug-paired chamber for each group.

## Results

### A three-day CPP protocol is capable of capturing persistent inflammatory joint pain

To determine whether intra-articular lidocaine can induce place preference in animal models of joint pain, we conducted an initial study utilizing a previously validated model of acute inflammatory joint pain, the single injection knee CFA model (33) (Figure 1A). Animals assessed in the Rush study developed weight-bearing asymmetry at day two post i.a. injection of CFA compared to controls, and weight-bearing deficits resolved by day 30 post injection, as expected with the resolution of knee swelling (Day 2: p<0.0001; Day 30: p=0.5363; Figure 1B; Supplemental Figure 1). Lab 2 (UNE) had similar results; mice injected with CFA at day two post injection placed less weight on the affected knee compared to mice injected with saline, which resolved 28 days post injection (Day 2: p=0.0015; Day 28: p=0.9863; Figure 1C).

**Fig 1.**
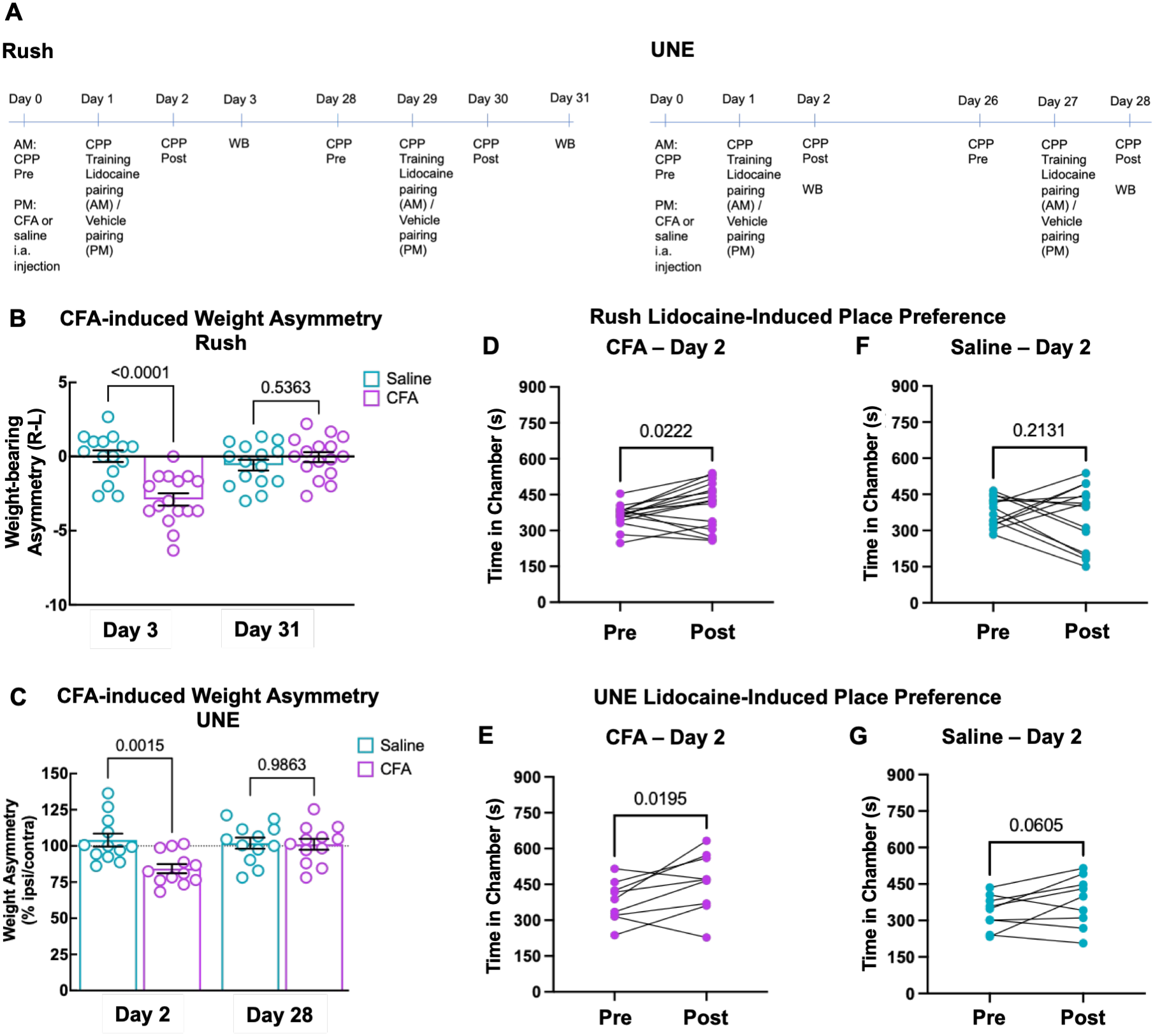
Three-day CPP protocol: Intra-articular lidocaine (4%, 5 pL) induces CPP in the CFA model when weight-bearing pain is present (Rush and UNE). **A:** Experimental design - the model was run in two independent laboratories. **B,C:** Weight-bearing asymmetry at early and late time points after CFA or Saline intra-articular injection (B) at Rush (n=15-16) or (C) at UNE (n=12). Two-way ANOVA with Sidak’s multiple comparisons test. Graph represents mean ± SEM. D,E: Comparison of time spent in the lidocaine-paired chamber pre- and post-lidocaine in CFA mice two days post injection (D: n=16; E: n=9). F,G: Comparison of time spent in the lidocaine-paired chamber pre- and post-lidocaine in Saline control mice two days post injection (F: n=14; G: n=9). **D,F:** One-tailed Wilcoxon matched-pairs signed-rank test (Hi: post > pre). **E,G:** One-tailed paired t-test (Hi: post > pre). D-G: Each dot is an individual mouse. Supplemental Figure 2 shows the late time point data for time spent in the lidocaine-paired chamber

In both labs, mice injected with CFA spent an increased amount of time in the lidocaine-paired chamber compared to their pre-lidocaine testing time (Rush median post-pre = 72.3 s, IQR -36.53 to 99.98 s; p=0.0222; UNE median post-pre = 101.0 s, IQR 2.50 to 139.6 s; p=0.0195, Figure 1 D-E). Vehicle-injected mice did not spend more time in the lidocaine-paired chamber, indicating that a preference for lidocaine is specific to animals experiencing acute inflammatory joint pain (Rush median post-pre = −29.55 s, IQR −157.1 to 123.5 s; p=0.2131; UNE median post-pre = 67.30 s; IQR -34.20 to 112.0 s; p=0.0605, Figure 1 F-G).

Four weeks after the initial CFA injection, mice that had previously demonstrated a preference to the lidocaine-paired chamber no longer spent more time in the lidocaine-paired chamber (Rush median post-pre = 14.90 s, IQR -84.63 to 147.4 s; p=0.2204; UNE median post-pre = 12.5 s, IQR -66.40 to 48.80; p=0.4829, Supplemental Figure 2 A,B). This lack of preference suggests a resolution in pain behavior without lasting associations of pain relief to that chamber, consistent with a resolution in joint swelling and weight-bearing asymmetry by that time point. Control animals maintained a lack of preference at the four-week test (Rush median post-pre = −23.40 s, IQR −111.4 to 144.6 s; p=0.5000; UNE median post-pre = −10.50 s, IQR -76.28 to 122.5 s; p=0.3754, Supplemental Figure 2 C,D).

Together these data confirm that mice with acute inflammation in the knee joint develop place preference in response to intra-articular lidocaine at a time point when weight-bearing asymmetry is also detectable, and this resolves when inflammation resolves.

### Lidocaine is ineffective in inducing place preference in chronic OA models

Next, we examined whether mice subjected to a model of OA knee pain, the PMX model, would be sensitive to intra-articular lidocaine-induced place preference. Weight-bearing was assessed prior to surgery and again every two weeks until 14 weeks after surgery. PMX surgery, in comparison to sham, caused mice to begin placing less weight on their operated limb at 10 weeks after surgery, which was maintained through week 14 (10 weeks p=0.006; 12 weeks p<0.001; 14 weeks p<0.001, Figure 2A). CPP was conducted at the initial onset of weight-bearing asymmetry, 10 weeks after surgery; however, neither PMX nor sham surgery caused mice to display a preference for the lidocaine-paired chamber (PMX median post-pre = 50.70 s, IQR −29.95 to 111.5 s; p=0.1082; Sham median post-pre = −26.35 s, IQR −99.13 to 49.73 s; p=0.1516, Figure 2B-C). At 14 weeks after surgery, a similar result was observed where neither group developed a preference for the lidocaine-paired chamber (PMX median post-pre = −1.3 s, IQR −90.50 to 66.75 s; p=0.5000; Sham median post-pre = 61.70 s, IQR −95.68 to 106.7; p=0.3110, Figure 2D-E).

**Fig 2.**
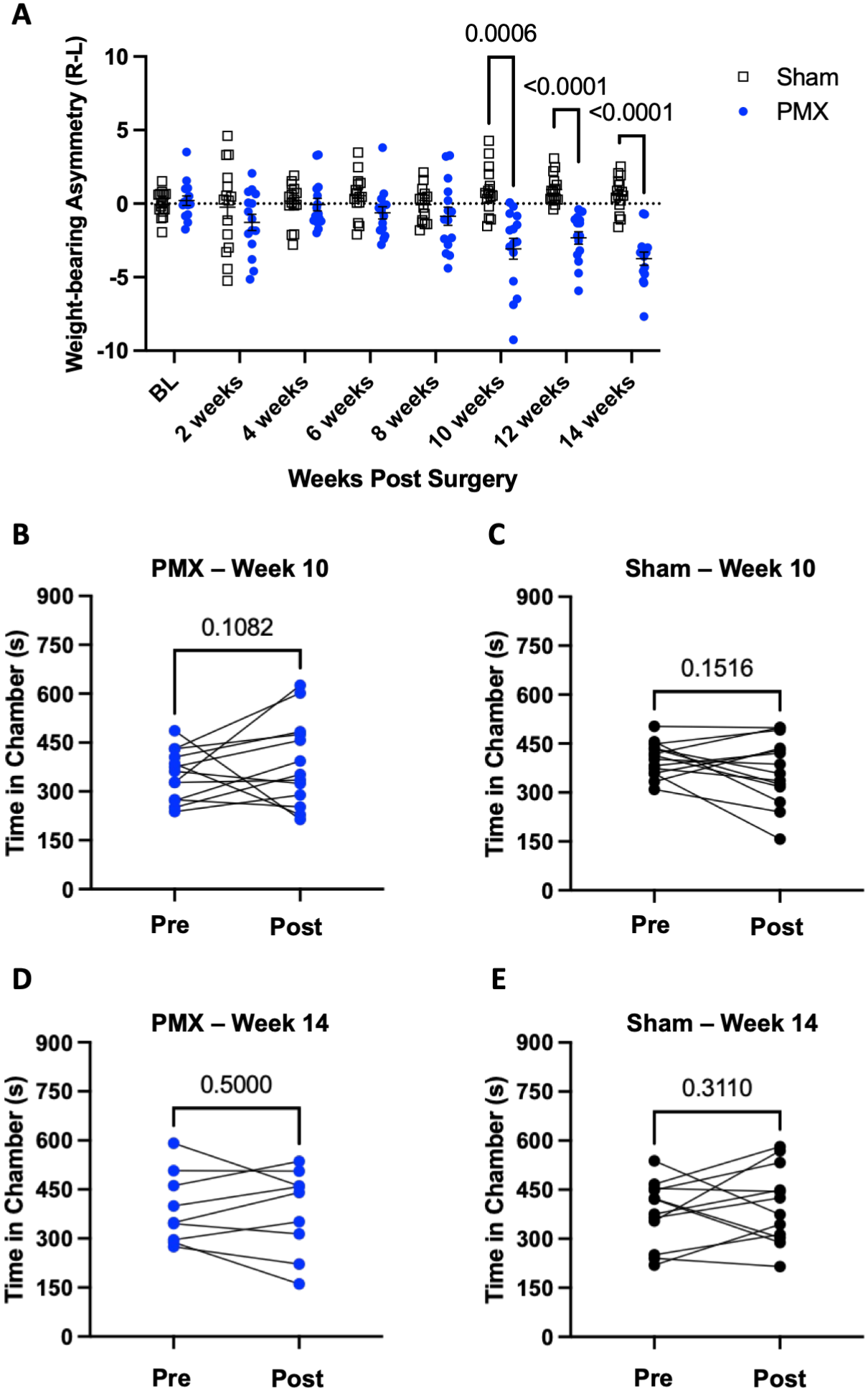
Three-day CPP protocol: Intra-articular lidocaine (4%, 10pL) does not induce place preference in the PMX model of OA (Rush). **A:** Time course data demonstrating the mice used in the CPP experiment developed weight-bearing deficits (n=15). Repeated measures two-way ANOVA Sidak’s post hoc analysis. B: Comparison of time spent in lidocaine-paired chamber pre- and post-lidocaine in PMX mice 10 weeks *post* operatively (n=13). **C:** Comparison of time spent in lidocaine-paired chamber pre- and post-lidocaine in sham mice 10 weeks post operatively (n=14). Mice tested at 10 weeks were retested at 14 weeks *post* operatively. D: Comparison of time spent in the lidocaine-paired chamber pre- and post-lidocaine in PMX mice (n=9). E: Comparison of time spent in lidocaine-paired chamber pre- and post-lidocaine in sham mice (n=12). B-E: One-tailed Wilcoxon matched-pairs signed-rank test (Hi: post > pre). A-E: Each point is an individual mouse.

Given that the weight-bearing task measures stationary mechanical loading, it may not reflect the timepoint when persistent pain develops in mice. Further, PMX mice at the time of the CPP testing were older than the CFA mice. Therefore, we examined whether adding a second day of habituation to build the association of a chamber to lidocaine would be beneficial. Again, we first validated the four-day CPP protocol using the CFA model, but for this experiment older mice were used to match the age of the mice in the PMX experiment. We found that two exposures of intra-articular lidocaine induced a strong place preference to this chamber in the mice injected with CFA (p = 0.0027, Supplemental Figure 3). To validate the four-day protocol in OA we again used the PMX model. As with our initial study, mice subjected to PMX began to place less weight on their operated limb compared to sham surgery at 12 weeks after surgery, which was maintained up to the 20-week testing timepoint (12 weeks p=0.0206; 16 weeks p=0.0351; 20 weeks p=0.0009, Figure 3A). When the 4-day CPP protocol was performed on mice 20 weeks after surgery, mice subjected to PMX surgery did not develop a preference for the lidocaine-paired chamber (PMX median post-pre = -47.65, IQR −97.63 to −2.750; p=0.0244, interpreted as not statistically significant since the group moved in the opposite to the predicted direction, Figure 3B). Similarly, no association with the lidocaine-paired chamber was detected for the mice after sham surgery (Sham median post-pre = 8.2 s, IQR -40.40 to 61.80; p=0.3125, Figure 3C). At 24 weeks after surgery, topical lidocaine was applied in addition to i.a. injection of lidocaine, to mitigate any pain associated with the i.a. injection; again, place preference was not apparent (PMX median post-pre = -58.90 s, IQR −130.2 to −14.45; p=0.0527 (moved in direction opposite to the predicted direction), Figure 3D). To confirm that i.a. lidocaine can reduce weight-bearing pain, we utilized our static weight-bearing test and found that i.a. lidocaine could effectively reduce weight-bearing asymmetry in mice 24 weeks after PMX surgery (pre: -4.950 ± 0.6652 g; post: −1.367 ± 0.6653 g; p=0.0007, Figure 3E).

**Fig 3.**
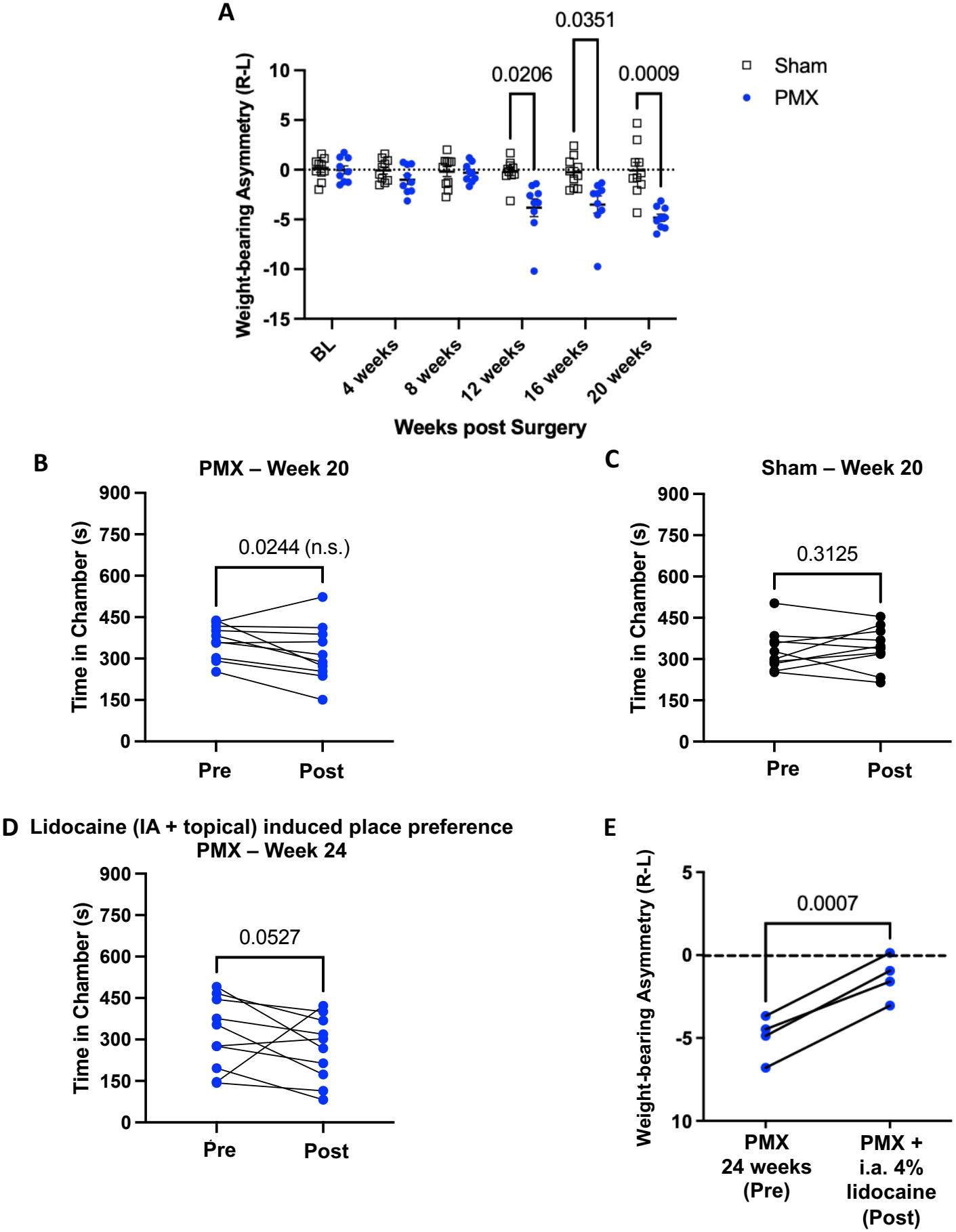
Four-day CPP protocol in the PMX model using i.a. Lidocaine (4%, 10 μL) or i.a. + Ebanel Numb 520 Topical Lidocaine (Rush). Increased training time does not induce lidocaine place preference in male mice in the PMX model. **A:** Time course data demonstrating the mice used in the CPP experiment developed weight-bearing deficits (n=9 PMX; n=10 sham). Repeated measures two-way ANOVA Sidak’s post hoc analysis. **B:** Comparison of time spent in lidocaine-paired chamber pre- and post-lidocaine in PMX mice 20 weeks *post* operatively (n=10). **C:** Comparison of time spent in lidocaine-paired chamber pre- and post-lidocaine in sham mice 20 weeks *post* operatively (n=10). **D:** Comparison of time spent in i.a. and topical lidocaine-paired chamber pre- and post-lidocaine in PMX mice 24 weeks post operatively (n=10). **E:** Weight-bearing asymmetry in PMX mice pre- and post-lidocaine injection (n=4). **B-D:** One-tailed Wilcoxon matched-pairs signed-rank test (H_1_: post > pre). In B, the p-value is not considered to be significant since post < pre which was not consistent with the a priori hypothesis. Similarly, in D, the post < pre which was not consistent with the a priori hypothesis. **E:** Two-tailed paired t-test. Each point is an individual mouse

Results from these studies suggest that intra-articular lidocaine is ineffective in inducing CPP but is effective in reducing static weight-bearing asymmetry in mice after PMX surgery.

### Intraperitoneal gabapentin elicits a place preference response in the PMX model

Local acute anesthesia by lidocaine was ineffective in inducing CPP in the PMX model. We next set out to test whether a systemic injection of gabapentin, a treatment used for neuropathic pain, could induce CPP after PMX. We first established the dose of gabapentin in a pilot experiment and determined that a gabapentin dose of 100 mg/kg i.p induced place preference in naïve mice (Supplementary Figure 4). Therefore a dose of 30 mg/kg, i.p. was chosen for this study based on prior findings that this dose induces CPP in a mouse model of pain associated with sickle cell disease (30). Male mice, 14 weeks after PMX, spent an increased amount of time in the gabapentin-paired chamber (PMX median post-pre = 89.05 s, IQR -71.10 to 124 s; p=0.0338, Figure 4A), while sham surgery did not induce a preference (Sham median post-pre = 52.20 s, IQR −120.4 to 129.3 s; p=0.3193, Figure 4B). UNE confirmed these results in female mice; following PMX surgery, mice spent more time in the gabapentin-paired chamber while sham surgery did not induce a preference (PMX median post-pre = 78.30 s, IQR 0.0 to 112.5 s; p=0.0248; Sham median post-pre = 5.40 s, IQR −28.43 to 93.90 s; p= 0.1709, Figure 4C,D). To confirm that gabapentin can reduce weight-bearing pain, static weight-bearing was performed. At 16 weeks following PMX surgery, mice placed more weight on their OA limb following gabapentin treatment compared to vehicle (vehicle: -3.547 ± 0.8982 g; gabapentin: 1.573 ± 0.8544 g; p=0.0033, Figure 4E). Taken together, results from the study suggest that gabapentin, used to treat neuropathic pain, can induce place preference in OA mouse models. Based on the Rush dataset, a power analysis was conducted to guide future experiments using this dose of gabapentin; this yielded an effect size: d_z = 0.54 and 24 mice needed for 80% power to detect an alpha = 0.05. Calculations using the UNE dataset yielded an effect size: d_z = 0.93 and 10 mice would be needed to reach 80% power to detect an alpha = 0.05.

**Fig 4.**
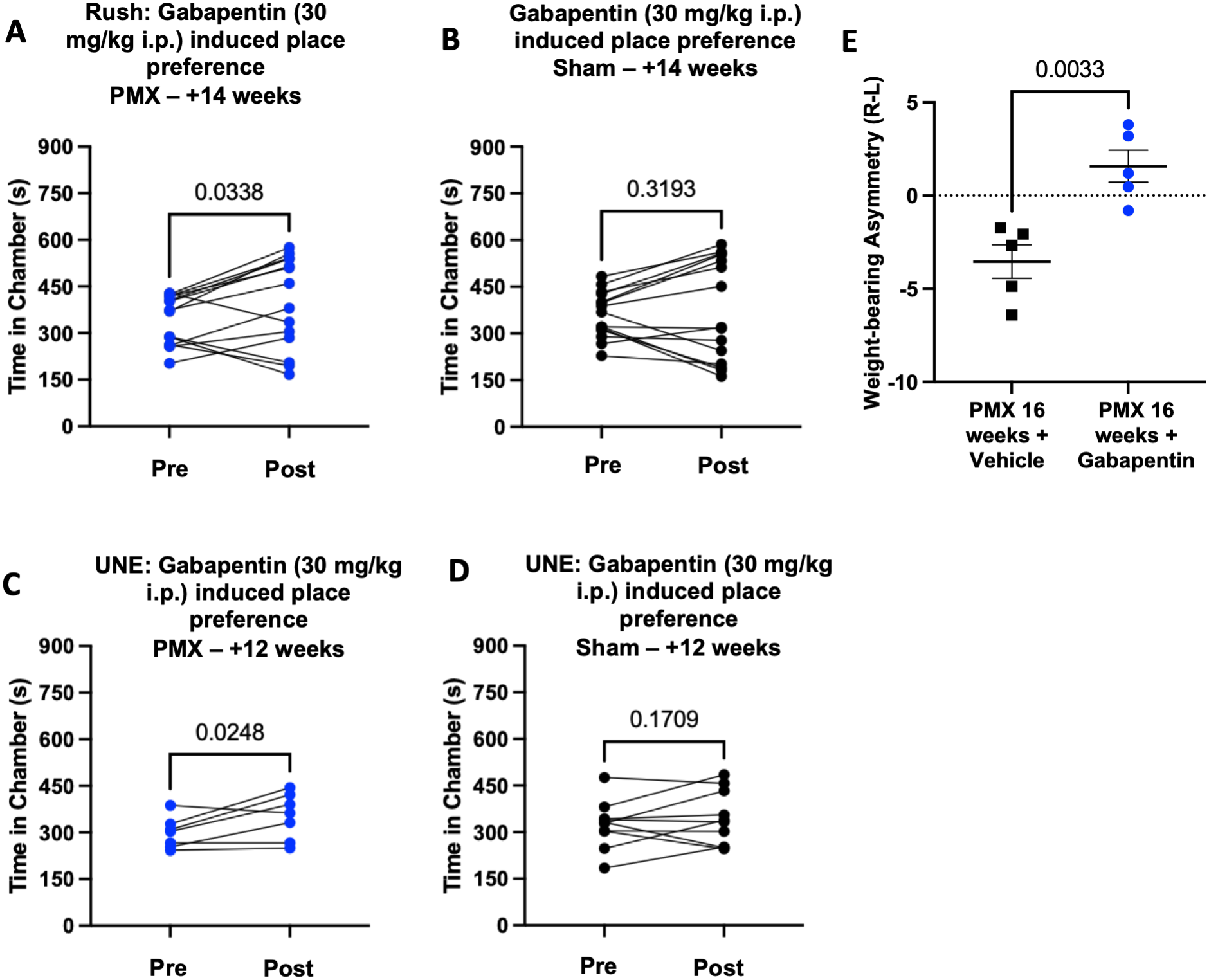
Four-day CPP protocol in the PMX model using systemic gabapentin (30 mg/kg, i.p.) (Rush and UNE). **A,B,E:** Rush. **C,D:** UNE. **A:** Comparison of time spent in gabapentin-paired chamber pre- and post-gabapentin in male PMX mice (n=14). B: Comparison of time spent in gabapentin-paired chamber pre- and post-gabapentin in male Sham mice (n=15). A,B: One-tailed Wilcoxon matched-pairs signed-rank test (Hi: post > pre). C: Comparison of time spent in gabapentin-paired chamber pre- and post-gabapentin in female PMX mice; n=7. D: Comparison of time spent in gabapentin-paired chamber pre- and post-gabapentin in female Sham mice; n=10. C,D: One-tailed paired t-test (Hi: post > pre). E: Comparison of weight-bearing asymmetry in male PMX mice injected with vehicle (n=5) or i.p. gabapentin (n=5), unpaired t-test. Each point is an individual mouse.

## Discussion

The results highlight the reproducibility of CPP in models of inflammatory and OA-related joint pain. Importantly, the drug used to induce the CPP is different between models, potentially indicating different mechanisms or types of pain driving the behavior. Mice injected intra-articularly with CFA, unlike saline controls, exhibited a preference for the intra-articular lidocaine-paired chamber using both the three- and four-day CPP protocol with the four-day protocol eliciting a stronger association between lidocaine and the chamber. However, in the late-stage of the PMX model, mice did not respond to intra-articular lidocaine using the three- or four-day protocol. Despite the lack of CPP, intra-articular lidocaine was effective in alleviating weight-bearing asymmetry, demonstrating that the intra-articular delivery was accurate. Finally, administration of i.p. gabapentin induced CPP in male and female mice following PMX surgery at both institutions.

Pain relief is rewarding in both clinical and preclinical settings (39). Pain relief resulting from treatments that do not inherently activate the reward pathway, such as peripheral nerve block with lidocaine, induced CPP and activated mesocorticolimbic reward circuits (25,40–43). Depending on the dose, MIA induces joint pain with or without a persistent pain phenotype shown through i.a lidocaine-induced CPP at higher doses of MIA in rats and mice (10–12). Here, we broaden these findings to inflammation-induced joint pain and surgery-induced osteoarthritis pain. These data suggest that this measure of non-evoked, persistent pain can be used across multiple models of joint pain. This opens an important avenue of inquiry into how mechanisms differ between mechanical evoked hypersensitivity associated with joint use pain and persistent pain that develops in subsets of OA patients. Prior research has demonstrated that joint use pain, such as pain measured by the incapacitance meter, and persistent pain measured by CPP are mechanistically distinct in the MIA model (10–12,44). Future studies are needed to explore mechanistic differences between these pain states. Such efforts across multiple models of joint pain are required to develop improved pain therapeutics across this heterogeneous pain population.

We and others have reported that low doses of gabapentin do not elicit a response in uninjured animals (28,31). Gabapentin alleviates pain through inhibition of excitatory neurons via the α2δ subunit in the DRG (45), and through modulation of descending pain modulatory circuits (46,47). Preclinically, gabapentin and pregabalin have shown analgesic efficacy in many models of pain, with better efficacy in nerve injury models compared to inflammation models (28,29,31,48,49). Our study adds to this literature demonstrating gabapentin’s effectiveness in alleviating weight-bearing asymmetry and in inducing place preference in OA mice of both sexes. Notably, prior studies have demonstrated changes in efficacy of pharmacological management of OA pain within the MIA model (10,12,47,50). These observations, along with observation of increased expression of activating transcription factor 3 (ATF3), a marker of nerve injury, has led to the proposal that late-stage OA pain and the emergence of persistent pain may be linked to nerve injury in the MIA model (11,51,52). Evidence of damage in saphenous nerve axons has also been reported in male rats in the medial meniscal transection model (53). Whether this occurs in other models with slower onset of joint degeneration and pain behaviors, such as the PMX model, remains to be evaluated. This is important in the context of defining mechanisms across different joint pain models.

The lack of lidocaine place preference in the PMX model is of interest given the use of lidocaine in prior studies (10–12). It is possible that the volume used was not sufficient to block sensory input from the ongoing fibers despite efficacy in reducing weight-bearing pain and despite no additional benefit from adding a topical lidocaine component. Notably, lidocaine injections into rat knee joints were 200 microliters, a volume that is much larger than the joint cavity (10). Future studies exploring potential contributions of joint degeneration across multiple compartments of the joint may shed light on mechanisms underlying peripheral sensitization driving different aspects of OA joint pain. Moreover, studies exploring the relative roles of spinal sensitization and descending pain modulation are needed. Several studies indicate a role of spinal sensitization in mediating both mechanical hypersensitivity and ongoing pain (54). Within models of joint pain, there are multiple observations indicating spinal sensitization (12,55–58).

Moreover, multiple reports suggest an important role for descending pain facilitation in maintaining persistent pain states in nerve injury pain (59). Previous studies in the MIA model of joint pain demonstrate that descending pain modulation from the RVM maintains persistent pain, as RVM lidocaine induced CPP in rats with persistent joint pain (60). Clinical reports suggest that including measures of descending pain modulation have reported that measures of pain sensitization and inefficient descending pain inhibition are associated with knee pain severity, persistent knee pain, and frequent knee pain (5–8,61). These observations have led to the suggestion that clinical testing for development of central sensitization and diminished descending inhibition will be important to provide a more comprehensive picture of patients in terms of risk stratification and pain phenotyping (61). The exact time point at which central sensitization develops remains to be resolved in the PMX model, but in the DMM model we have previously demonstrated that increases in microglial activation in the spinal cord can be observed by 8 weeks after surgery (55).

A strength of this study is demonstrating reproducibility of the CPP results across two laboratories and institutions. It is recognized that non-evoked behavioral tests have greater animal-to-animal variability than evoked tests and therefore establishing the number of animals required to detect differences at any facility is required. We provide protocols in two models that can be used for this purpose prior to testing novel drugs.

## Conclusions

The proposed CPP paradigm is effective in assessing ongoing pain in mouse models of surgically-induced osteoarthritis and in CFA inflammatory joint pain. Gabapentin is effective in unmasking ongoing pain via the CPP in PMX male and female mice across 2 laboratories, suggesting it is a reproducible measure for the development of persistent pain in this model of osteoarthritis. We believe incorporating the CPP paradigm together with evoked measures of pain can provide information on the aspects of pain that a novel agent is targeting. For example, the CPP protocol can be used to assess the efficacy of novel analgesics. Given the heterogeneity of pain and the relative lack of efficacy of current treatments in patients with persistent pain (7), addressing multiple aspects of joint pain is critical to develop a translationally relevant testing pipeline in animals with the long-term goal to create comprehensive treatment strategies for patients.

## List of abbreviations

ACLR: anterior cruciate ligament rupture
ANOVA: analysis of variance
ATF3: activating transcription factor 3
CFA: Complete Freund’s adjuvant
CPP: conditioned place preference
DMM: destabilization of the medial meniscus
DRG: dorsal root ganglion
FDA: Food and Drug Administration
IACUC: Institutional Animal Care and Use Committee
i.a.: intra-articular
IQR: interquartile range
i.p.: intraperitoneal
MIA: monosodium iodoacetate
NSAIDs: non-steroidal anti-inflammatory drugs
OA: osteoarthritis
PMX: partial medial meniscectomy
RVM: rostral ventromedial medulla
SEM: standard error of the mean
TRPV1: transient receptor potential vanilloid 1
UNE: University of New England
WT: wild type

## Declarations

### Ethics approval and consent to participate

All procedures were approved by the institutional animal care and use committee (IACUC) at each institution.

### Consent for publication

Not applicable.

### Availability of data and materials

The datasets used and/or analyzed during the current study are available from the corresponding author on reasonable request.

### Authors’ contributions

NA performed animal experiments at Rush, acquired and analyzed the CPP data at Rush and participated in drafting the work. AMM contributed to the conception and design of the work, interpretation, and revision of the manuscript. VE performed the animal experiments at UNE. SI performed animal experiments at Rush. TK and REM contributed to the conception and design of the work, analysis and interpretation of data, and drafting the manuscript. All authors read and approved the final manuscript.

## Acknowledgements

We acknowledge the Chicago Center on Musculoskeletal Pain for support of the behavioral space to perform these experiments and the UNE for collection of behavioral data and training provided by the Center for Pain Research Behavior Core (RRID:SCR_017883). This work was also supported by helpful discussions with the RE-JOIN consortium, an NIH HEAL-funded team science initiative to identify the biological underpinnings of chronic joint pain. The RE-JOIN consortium consists of: Armen Akopian, Kyle Allen, Alejandro Almarza, Benjamin Arenkiel, Yangjin Bae, Bruna Balbino de Paula, Anita Bandrowski, Mario Danilo Boada, Jacqueline Boccanfuso, Jyl Boline, Dawen Cai, Dellina Carpio, Robert Caudle, Racel Cela, Yong Chen, Rui Chen, Brian Constantinescu, Ibdanelo Cortez, Yenisel Cruz-Almeida, M. Franklin Dolwick, Chris Donnelly, Zelong Dou, Joshua Emrick, Malin Ernberg, Danielle Freburg-Hoffmeister, Spencer Fullam, Janak Gaire, Akash Gandhi, Benjamin Goolsby, Stacey Greene, Nele Haelterman, Michael Iadarola, Shingo Ishihara, Azeez Ishola, Sudhish Jayachandran, Zixue Jin, Frank Ko, Priya Kulkarni, Zhao Lai, Brendan Lee, Yona Levites, Carolina Leynes, Jun Li, Martin Lotz, Lindsey Macpherson, Tristan Maerz, Camilla Majano, Anne-Marie Malfait, Maryann Martone, Bella Mehta, Richard Miller, Rachel Miller, Michael Newton, Alia Obeidat, Merissa Olmer, Dana Orange, Miguel Otero, Kevin Otto, Folly Patterson, Marlena Pela, Sienna Perry, Theodore Price, Hernan Prieto, Russell Ray, Dongjun Ren, Margarete Ribeiro Dasilva, Alexus Roberts, Elizabeth Ronan, Oscar Ruiz, Shad Smith, Mairobys Socorro, Kaitlin Southern, Joshua Stover, Michael Strinden, Hannah Swahn, Evelyne Tantry, Sue Tappan, Luis Tovias Sanchez, Airam Vivanco-Estela, Joost Wagenaar, Lai Wang, Kim Worley, Joshua Wythe, and Jiansen Yan.

