## Supplemental Figures for "Analgesia-induced Conditioned Place Preference Distinguishes Weight-Bearing Pain and Persistent Osteoarthritis Pain"

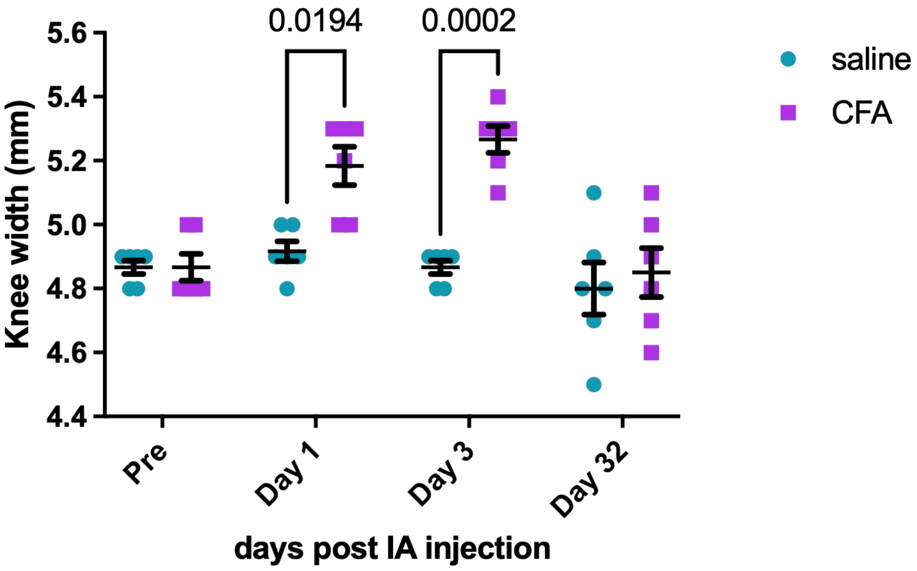


**Supp Fig 1. Knee Widths: Intra-articular CFA (5 µL) induces a robust knee swelling (Rush)**. Time course of CFA mouse knee swelling in one cohort (n=6); Two-way repeated measures ANOVA with Sidak’s multiple comparisons test. Mean±SEM. Each dot is an individual mouse.

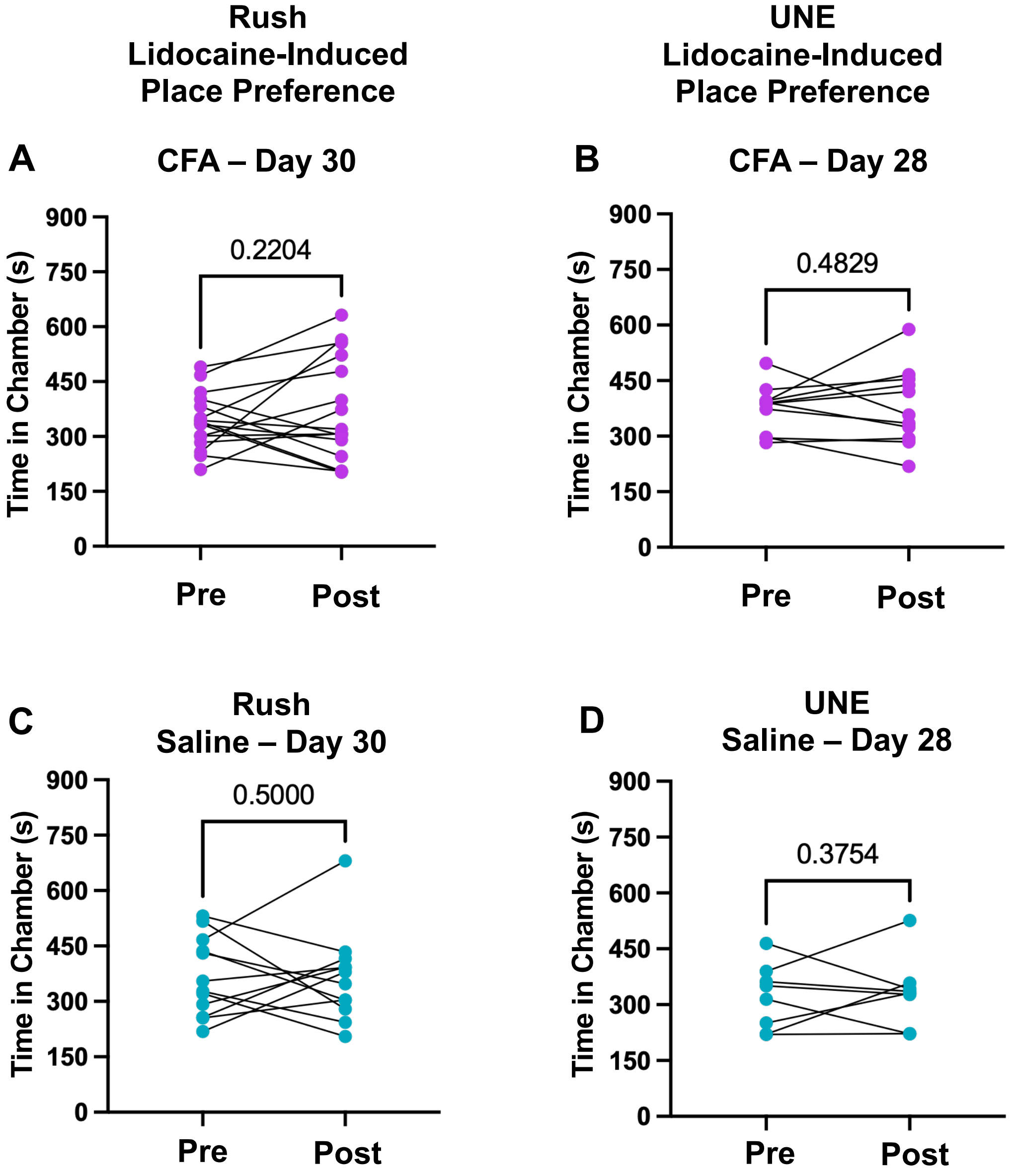


**Supp Fig 2. Three-day CPP protocol: Intra-articular lidocaine (4%, 5 µL) no longer induces CPP in the CFA model when knee swelling and weight-bearing pain has resolved (Rush and UNE).** **A,B:** Comparison of time spent in the lidocaine-paired chamber pre- and post-lidocaine in CFA mice 28-30 days post injection (A: n=16; B: n=11). **C,D:** Comparison of time spent in the lidocaine-paired chamber pre- and post-lidocaine in Saline control mice 28-30 days post injection (C: n=12; D: n=8). **A,C:** One-tailed Wilcoxon matched-pairs signed-rank test ($H_1$: post > pre). **B,D:** One-tailed paired t-test ($H_1$: post > pre). **A-D:** Each dot is an individual mouse.

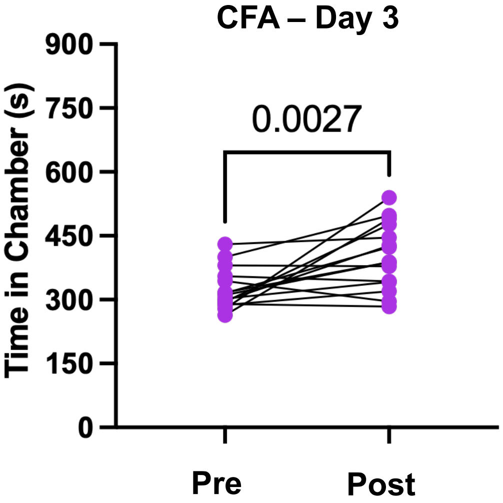


**Supp Fig 3. Four-day CPP protocol: Intra-articular lidocaine (10 µL) induces stronger CPP in the CFA model (Rush)**. Comparison of time spent in the lidocaine-paired chamber pre lidocaine and post lidocaine in CFA mice two days post injection (n=15); One-tailed Wilcoxon matched-pairs signed-rank test ($H_1$: post > pre). Each dot is an individual mouse.

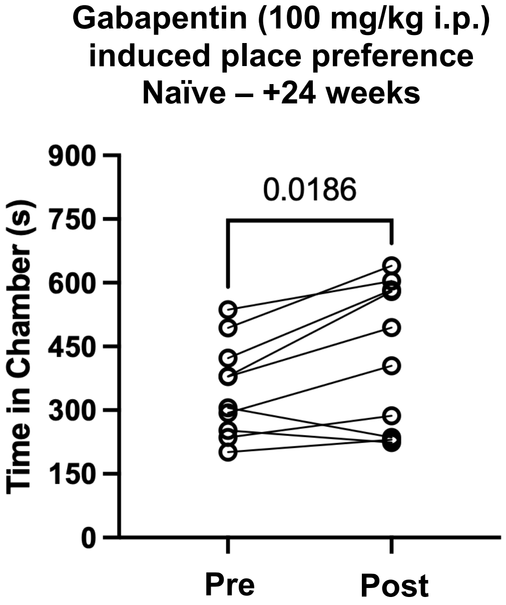


**Supp Fig 4. Higher dose of gabapentin affects naïve mice (Rush).** Comparison of time spent in the gabapentin-paired chamber pre- and post-training in naïve mice 24 weeks (n=10). One-tailed Wilcoxon matched-pairs signed-rank test ($H_1$: post > pre).
